# Null-model Expectations for Protein-coding Potential in Viroid Genomes

**DOI:** 10.64898/2026.12.25.776770

**Authors:** Ilya O. Blokhin

## Abstract

Viroids are plant-pathogenic RNAs of 247-434 nucleotides (nt) conventionally classified as non-coding. Yet their closed, structured genomes resemble circular RNAs (circRNAs) which can be translated in eukaryotic cells; furthermore, several isolated reports have suggested that viroids might have a protein-coding potential. We therefore developed a computational pipeline to comprehensively interrogate viroid genomes for protein-coding capacity, calibrated it using the library of random sequences, applied it to 31 viroid genomes (from both the *Pospiviroidae* and the *Avsunviroidae* families), and validated against RNA-based genomes known to encode proteins. Simulation of 9,000 random circRNAs (matched to viroid length and base composition) showed that 64–74% of random GC-rich 359-nt circles contained an AUG-initiated open reading frame (ORF) of at least 50 codons on one of the two strands, and 9–14% one of at least 100 codons, so ORF presence alone did not appear to be informative at this genome size. No viroid genome showed a protein-coding signal; likewise, no viroid genome contained a longer ORF than its own dinucleotide-matched shuffles (median two-pass ORF 24 codons against a matched-null median of 40). At the same time, our pipeline detected protein-coding sequences in satellite of rice yellow mottle virus (scRYMV) and *Streptococcus sanguinis SK36* obelisk (SS-Ob). In the 220-nt scRYMV, the virusoid which is known to be translated, the documented 146-codon ORF was also significant against the genome’s own dinucleotide-matched shuffles (*p* = 0.016), provided the ORF was permitted to complete two full circuits of the molecule. In the 1,137-nt SS-Ob, whose genome is predicted to encode a single protein, Oblin-1, the 230-codon ORF occupying 61% of the molecule was recovered without any restriction of strand or frame and exceeded all but one of 10,000 dinucleotide-matched shuffles (*p* = 0.0002). In summary, our results indicate that known viroids are unlikely to harbor protein-coding potential.

## INTRODUCTION

Viroids are single-stranded, covalently closed circular RNAs <500 nucleotides (nt) in length. They are the smallest known infectious agents; unlike viruses, they have no protein coat and entirely depend on host cell machinery for replication (1). Viroids are known to infect multiple plants. Since potato spindle tuber viroid (PSTVd) was discovered in 1971 (2), more than 30 viroid species have been described (3), several of which cause economically important diseases in crops such as potato, tomato, citrus, hop, avocado, and coconut (4). Their genomes fold into compact, highly base-paired secondary structures which protect them from degradation and mediate their interactions with host factors (2, 5, 6). Viroids are divided into two families: *Pospiviroidae* replicate in the nucleus and lack ribozymes while *Avsunviroidae* replicate in chloroplasts and carry hammerhead ribozymes (7–11). Both families replicate by RNA-to-RNA rolling-circle mechanisms which rely on host enzymes (12–14).

Viroids are generally considered to be non-coding (15), although this assumption is based largely on the investigation of specific viroids and/or indirect findings. For example, introduction of RNA from two viroids, PSTVd and citrus exocortis viroid, did not lead to detectable protein synthesis in cell-free systems or *Xenopus* oocytes (16–19). Also, viroid RNA is known to lack a cap, a poly(A) tail, or a canonical initiation context (20), further suggesting the lack of protein-coding capacity. Viroid replication and pathogenicity have been rather explained by RNA structural motifs and RNA-protein and RNA-RNA interactions, including viroid-derived small RNAs that silence host genes (21–24). At the same time, a few reports indicated that viroids could have potential to encode proteins or polypeptides. Hop stunt viroid and eggplant latent viroid were found to contain putative open reading frames (ORFs) whose predicted peptides carried subcellular localization signals matching the organelle in which each viroid replicated; mutating these ORFs reduced the biological efficiency of both agents, and circular forms of both co-sedimented with plant polysomes *in vivo* (25). A dedicated search for PSTVd-encoded peptides that combined ORF prediction, *in vitro* translation, and LC-MS/MS detected none, although the circular form of PSTVd was recovered in association with ribosomes (26). Computational and biological analyses of related organisms have demonstrated that various circular RNAs (circRNAs) can encode proteins. Thus, hepatitis delta virus (HDV) has a viroid-like circular genome and encodes delta antigen (27), and the recently described obelisks apparently encode proteins as well (28, 29). Besides, the 220-nt circular RNA of the virusoid associated with rice yellow mottle virus (scRYMV) encodes a 16-kDa basic protein from overlapping reading frames initiated at an internal ribosome entry site (30). Other recent observations also add weight to the possibility that viroids may have a protein-coding potential. Thus, circRNAs can be translated cap-independently, through internal ribosome entry sites or N6-methyladenosine (m6A) marks (31–34). Ribosome profiling and peptidomics studies have revealed many short ORF-encoded peptides that earlier annotations have not been able to identify (35, 36). Metatranscriptomic mining has expanded the known diversity of viroid-like circRNAs, some of which encode proteins (28, 37).

Given that a systematic analysis of the protein-coding capacity of viroids has not been undertaken, we set out to develop a computational pipeline to test the major clades of viroids, with the goal of determining how likely it is that viroid RNA can be translated. Because ORFs arise often by chance in short circular sequences (38), we first used random sequences and planted ORFs to determine the limits of detectability in composition-matched tests. Then, we applied this approach to screen genomes of viroids as well as two genomes with known protein-coding capacity: scRYMV and *Streptococcus sanguinis SK36* obelisk (SS-Ob) (28–30). We found that no viroid genome contained more ORF content than composition-matched random sequences, whereas the same pipeline detected a strong coding signal in both scRYMV and SS-Ob. Obtained results indicate that currently known viroids are unlikely to encode proteins.

## METHODS

### Null model of random circRNAs

Since viroids are replicated through both strands (14), the model based on the scanning both original and reverse strands was implemented. A circular strand was handled by concatenating three identical copies. Every AUG within the first copy defined a candidate ORF, which was extended downstream in the same reading frame until the first termination codon (UAA, UAG, or UGA) was encountered; frames were permitted to traverse the circular junction. Each start codon was counted separately, so nested ORFs sharing a stop codon counted as separate ORFs. A one-pass rule was employed, i.e. an ORF could not exceed the genome length, so every nucleotide was read at most once and the longest possible ORF is L/3 codons. Even though one-pass rule is conservative and well powered against ORFs that fit within a single circuit, it is blind by construction to products assembled from more than one circuit, which is the mechanism by which scRYMV produces its protein (30). We therefore also utilized a permissive rule, in accordance with which the frame could continue for one further turn, so the span could reach 2L and the same nucleotides could be read twice, as it would occur in rolling translation of a circular template. The permissive rule allowed a 359-nt circle to report an ORF of more than 200 codons, that is, more than 600 nt of coding sequence. We additionally defined a two-pass rule (span ≤ 2L + 3), which admits an ORF that completes two full circuits together with its terminating codon. We treated the one-pass and two-pass rules as co-primary, taking a genome as a candidate if it is significant under either; the permissive rule (span ≤ 2L) was reported for continuity with earlier analyses. Unless stated otherwise, results are given under the one-pass rule, with the two-pass values alongside. We simulated circRNAs genomes at three lengths (L = 246, 359, and 400 nt) and three GC contents (38%, 54%, and 60%), giving nine conditions with 1,000 replicates each (9,000 sequences). This range spans small viroids, such as avocado sunblotch viroid (ASBVd, 247 nt) and the coleus blumei viroids (249 nt), as well as large viroids, chrysanthemum chlorotic mottle viroid (399 nt) and apple hammerhead viroid (434 nt). The GC values also span the range observed across viroids, from the AU-rich ASBVd (38%) to the GC-rich nuclear viroids (which cluster between 53% and 62%). Two null models were used, as described before (39, 40), with modifications. In the zero-order model each base was drawn independently with P(G) = P(C) = GC/2 and P(A) = P(U) = (1 − GC)/2. Because real genomes have dinucleotide as well as base composition bias (41), we also used a first-order Markov model (42) in which the transition matrix was tuned to deplete or enrich CpG steps and to favor purine and pyrimidine runs, with row sums renormalized so that marginal GC was held at the target. All stochastic procedures used NumPy’s default pseudorandom number generator with a fixed seed to ensure reproducibility; results were insensitive to the choice of seed; proportions were reported with Wilson 95% confidence intervals.

### Dinucleotide-preserving null model for viroid genomes

Whereas simulated sequences are drawn from a null whose composition is specified *a priori*, an observed sequence requires a null distribution conditioned on its own composition. Matching only mononucleotide frequencies is insufficient, because genomes are also biased at the dinucleotide level (41), and such a bias alone can deplete or enrich particular trinucleotides, including AUG. A null that holds fixed dinucleotide composition therefore isolates any residual signal attributable to selection rather than to nearest-neighbor composition. We implemented a dinucleotide-preserving shuffle based on the correspondence between dinucleotide composition and Eulerian circuits (39, 43). Each of the four nucleotides was represented as a vertex, and each adjacent pair in the sequence as a directed edge between the corresponding vertices, so that edge multiplicities could reproduce the genome’s dinucleotide counts. Since the sequence is circular, every nucleotide occurrence contributed one outgoing and one incoming edge, so the de Bruijn multigraph was balanced; the native sequence was itself a Eulerian circuit, and every Eulerian circuit spelled a sequence with identical dinucleotide composition. Circuits were generated by randomly permuting the out-edge list at each vertex and tracing the resulting walk, with rejection and regeneration of any walk that failed to traverse all edges in a single circuit. For each viroid genome, independent shuffles were generated, as specified below. Each shuffle was analyzed with the identical ORF-detection procedure applied to the native sequence, scanning both the (+) strand and its reverse complement. The empirical *p* value for a genome was computed as (1 + *b*)/(1 + *N*), where *b* was the number of shuffles when total ORF content was equal or exceeded the observed value and *N* was the number of shuffles.

Trinucleotide depletion was assessed across all 64 trinucleotides, and *p* values were adjusted by the Benjamini–Hochberg procedure, as described previously (44). False discovery rate set at 5%, adjusted values were reported as *q*.

### Determination of predictive power of the ORF

To address whether a genuine ORF could be recognized against this background, we planted ORFs of known length in circRNAs of viroid size and asked how often the planted sequence was recovered. A coding block of *n* codons was built by sampling uniformly from the 61 sense codons, so that the block contained no internal termination signal, prefixed with AUG and terminated with UAA. The remainder of the circle was filled with random sequence generated at the target GC content, and the resulting molecule was treated as circular and scanned on both strands and in all three frames of each. Conditions spanned three genome lengths (246, 359, and 400 nt) at 54% GC and planted ORFs of 40 to 131 codons, so that the fraction of the molecule occupied by the coding block ranged from under a third to nearly its arithmetic maximum, and both the one-pass and two-pass span caps were evaluated. Each construct was then tested against 199 dinucleotide-preserving shuffles of itself, using the longest ORF as the statistic and the one-sided empirical *p* value (null ≥ observed), computed with the same (1 + b)/(1 + N) convention used above. Forty constructs were generated per condition, and the power was taken as the fraction with *p* < 0.05. Across multiple sequences, *p* values were adjusted by the Benjamini–Hochberg procedure, as described (44).

### Analysis of viroid genomes

Thirty-one full-length viroid genomes are publicly available and were retrieved from National Center for Biotechnology Information Database (45), Description of Plant Viruses Database (46), and Virus-Host Database (47). Sequences were treated as circular and both strands were scanned, as described above. Two statistical measures were computed per each genome: the longest ORF in codons under the one-pass rule and the number of AUG triplets on the two circular strands. Each genome was compared with 10,000 dinucleotide-preserving shuffles of itself, so that mononucleotide and dinucleotide composition were held exactly constant and any residual signal must arise at the trinucleotide level or above. One-sided empirical *p* values were computed with the usual +1 correction and adjusted across genomes by the Benjamini-Hochberg procedure, as described (44). For the genome-wide AUG test, counts were summed across genomes within each shuffle replicate, giving an exact Monte Carlo null for the total. We also computed the expectation under independent bases at each genome’s own GC content, which quantified how much of any depletion was already explained by base and dinucleotide composition.

### Analysis of scRYMV and SS-Ob

To test the pipeline against a circular RNA of viroid size that is known to encode a protein, the same analysis was applied to the scRYMV (NC_003380.1, 220 nt, 63.6% GC), the only virusoid reported to be translated (30). Because the 146-codon product described for this RNA requires the reading frame to traverse the circle twice, the longest-ORF statistic was computed under three span caps: the one-pass rule (span ≤ L), the permissive rule (span ≤ 2L) used above, and a two-pass rule (span ≤ 2L + 3) that admits an ORF completing two full circuits together with its terminating codon. The genome was compared with 10,000 dinucleotide-preserving shuffles of itself and analyzed identically to the analysis of viroid genomes. We also interrogated the *Streptococcus sanguinis SK36* obelisk (SS-Ob; Obelisk_000003; 1,137 nt, 41.9% GC), a viroid-like circular RNA whose genome is predicted to encode a single protein of the Oblin-1 superfamily (28). The sequence was verified before use, including length, base composition, absence of tandem repeats, and recovery of the 230-codon Oblin-1 ORF. The sequence was treated as circular and analyzed as the viroid genomes, against 10,000 dinucleotide-preserving shuffles of itself.

## RESULTS

### Random ORFs in viroid-sized circRNAs

Viroids are among the smallest known autonomously replicating nucleic acids, and their genomes fold into compact, extensively base-paired structures (6, 45–47). **Supplemental Table 1** summarizes the characteristics of viroids which were used to set the simulation parameters. In the null model, ORF presence rose steeply with GC content and length. For L = 359 nt under the one-pass rule, the median longest ORF was 41 codons at 38% GC, 58 codons at 54% GC, and 67 codons at 60% GC **(Figure 1A)**. Both GC content and genome length raised the chance of a long ORF arising at random: the probability of recovering at least one ORF of 50 codons or more rose from 0.17 at 30% GC to 0.77 at 66% GC for a 359-nt circle, and at any given GC content it was higher for longer genomes — at 54% GC, 0.47 at 246 nt, 0.64 at 359 nt, and 0.72 at 400 nt (**Figure 1B)** (the slight fall in P50 at 246 nt between 60% and 66% GC (0.548 to 0.513) resided within the Monte Carlo error at n = 1,000 (two-proportion p = 0.12) and did not indicate the reversal). At L = 359 nt, P50 – the probability of at least one ORF of 50 codons or more – was 0.311 (95% CI 0.283–0.340) at 38% GC, 0.644 (0.614–0.673) at 54% GC, and 0.738 (0.710–0.764) at 60% GC, while P100 – the corresponding probability for an ORF of at least 100 codons – was 0.005 (0.002–0.012), 0.085 (0.069–0.104), and 0.144 (0.124–0.167), respectively **(Table 1)**. At L = 246 nt, no random molecule contained an ORF of 100 codons or more in any condition, although this follows from the one-pass rule rather than from composition, since the longest ORF a 246-nt circle could carry is only 82 codons. Nonetheless, P50 ranged from 0.211 to 0.548, and the 95th percentile of the longest ORF reached 78 codons at 60% GC **(Table 1)**. At L = 400 nt, the results resembled data observed at 359 nt (P50: 0.340–0.806; P100: 0.015– 0.214) **(Table 1)**.

**Figure 1.**
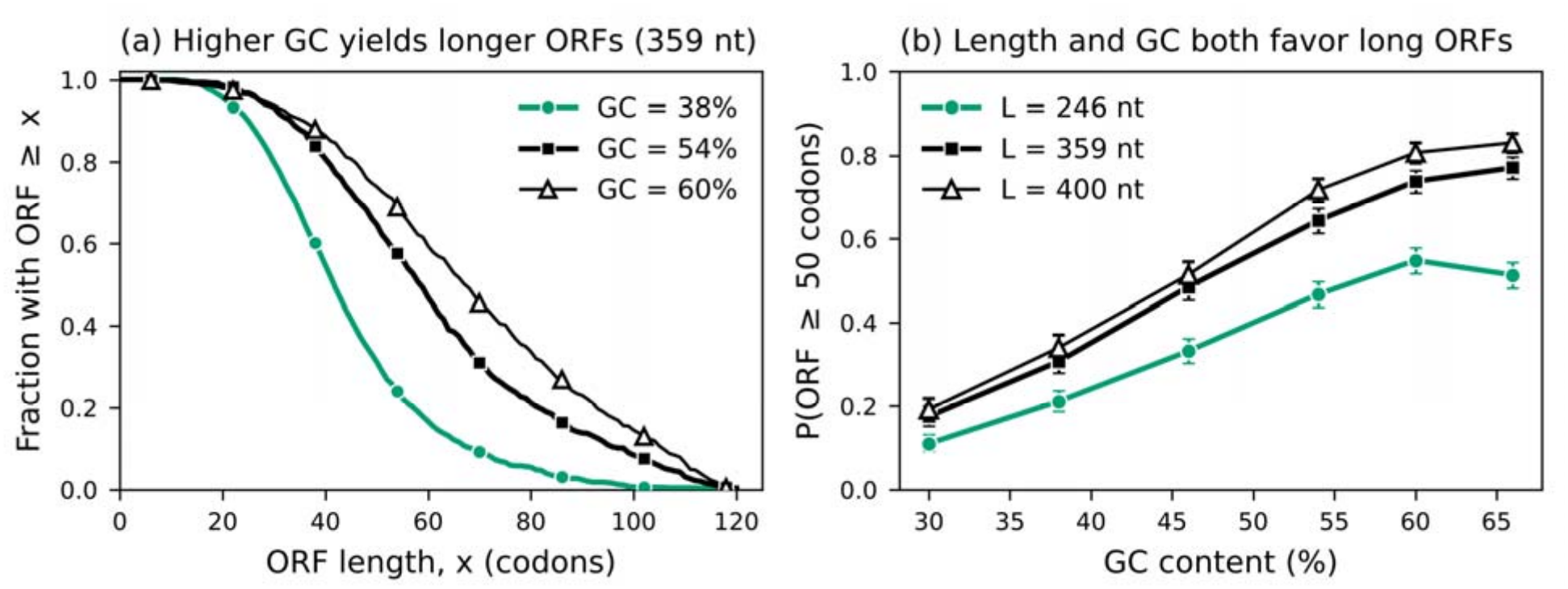
Null expectations for ORFs in random circular RNAs. (a) Fraction of random 359-nt circular RNAs whose longest AUG-initiated ORF (either strand) is at least x codons, at three GC contents. (b) Probability of at least one ORF of 50 codons or more as a function of GC content for three genome lengths. One-pass rule; n = 1,000 sequences per condition. Error bars indicate Wilson 95% confidence intervals for a binomial proportion.

**Table 1.** Longest ORF and ORF probabilities in random circular RNAs (1,000 replicates per row; both strands analyzed; ORFs of at least 30 codons counted).

| Length (nt) | GC (%) | Median longest ORF | 95th pct | P50 | 95% CI | P100 | 95% CI | ORFs per molecule |
|---|---|---|---|---|---|---|---|---|
| 246 | 38 | 35 | 67 | 0.211 | 0.187–0.237 | 0.000 | 0.000–0.004 | 1.19 |
| 246 | 54 | 48 | 77 | 0.467 | 0.436–0.498 | 0.000 | 0.000–0.004 | 1.86 |
| 246 | 60 | 51 | 78 | 0.548 | 0.517–0.579 | 0.000 | 0.000–0.004 | 1.82 |
| 359 | 38 | 41 | 80 | 0.311 | 0.283–0.340 | 0.005 | 0.002–0.012 | 1.82 |
| 359 | 54 | 58 | 106 | 0.644 | 0.614–0.673 | 0.085 | 0.069–0.104 | 2.92 |
| 359 | 60 | 67 | 111 | 0.738 | 0.710–0.764 | 0.144 | 0.124–0.167 | 3.06 |
| 400 | 38 | 42 | 84 | 0.340 | 0.311–0.370 | 0.015 | 0.009–0.025 | 2.04 |
| 400 | 54 | 63 | 113 | 0.717 | 0.688–0.744 | 0.120 | 0.101–0.142 | 3.40 |
| 400 | 60 | 72 | 122 | 0.806 | 0.780–0.829 | 0.214 | 0.190–0.240 | 3.53 |

### ORF expectations are largely insensitive to dinucleotide structure

Because real sequences are not composed of independent bases (48, 49), we repeated the "359-nt length + 54% GC" condition under a family of first-order Markov models in which CpG steps were depleted or enriched and runs of purines or pyrimidines were favored, alone and in combination. The model in which neither bias was imposed reproduced the zero-order values exactly (median longest ORF 58 codons, P50 0.644, P100 0.085), confirming that the first-order machinery reduces to the independent-base case when nearest-neighbor frequencies are left unchanged. The two biases then acted in opposite directions. Depleting CpG steps lowered ORF content, while enriching CpG raised it, with P100 moving from 0.057 to 0.112, as the CpG multiplier went from 0.4 to 2.0. Favoring purine and pyrimidine runs lowered ORF content at every CpG level, from 0.085 to 0.065 in the unbiased case and from 0.112 to 0.081 in the CpG-enriched case. Across all examined models the median longest ORF stayed within a narrow band of 49 to 60 codons, P100 ranged from 0.046 to 0.112 with the zero-order value of 0.085 near the middle of that range, and P50 from 0.497 to 0.686 against a zero-order value of 0.644 **(Table 2)**. It appears, therefore, that the dinucleotide composition shifts the null by a factor of roughly two in P100, but random ORFs of this length still appear to be relatively common in random circles of viroid size and composition (which is in line with findings from other organisms (50)).

**Table 2.**
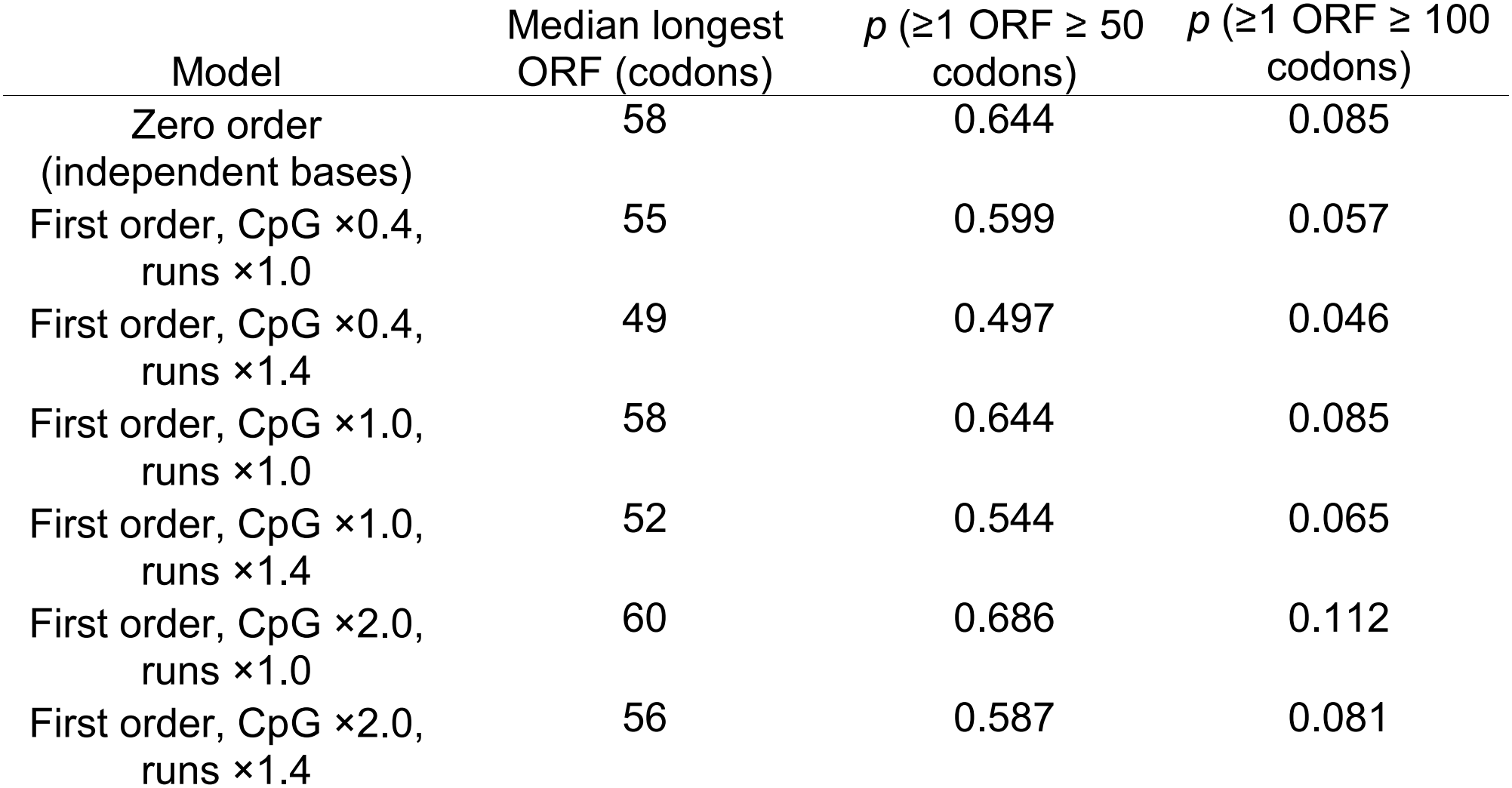
Sensitivity of the null to dinucleotide structure (L = 359 nt, GC = 54%, one-pass rule, 1,000 replicates per row).

| Model | Median longest ORF (codons) | *p* (≥1 ORF ≥ 50 codons) | *p* (≥1 ORF ≥ 100 codons) |
|---|---|---|---|
| Zero order (independent bases) | 58 | 0.644 | 0.085 |
| First order, CpG ×0.4, runs ×1.0 | 55 | 0.599 | 0.057 |
| First order, CpG ×0.4, runs ×1.4 | 49 | 0.497 | 0.046 |
| First order, CpG ×1.0, runs ×1.0 | 58 | 0.644 | 0.085 |
| First order, CpG ×1.0, runs ×1.4 | 52 | 0.544 | 0.065 |
| First order, CpG ×2.0, runs ×1.0 | 60 | 0.686 | 0.112 |
| First order, CpG ×2.0, runs ×1.4 | 56 | 0.587 | 0.081 |

### Detection of ORF in circRNAs

We then asked if a tentative protein-coding sequence would be recognized by our pipeline. We planted ORFs of known length into viroid-length circles and tested them against dinucleotide-preserving shuffles of the same molecule. We observed that the detection depended strongly on what fraction of the genome the ORF occupied. In a 359-nt circle, a genuine 80-codon ORF was detected at the 5% level in 7% of trials, a 100-codon ORF was detected in 40% of trials, whereas a 117-codon ORF – within two codons of the arithmetic maximum the genome can hold – was detected reliably **(Figure 2** **and Supplemental Table 2)**. The same relationship held at other lengths: a 100-codon ORF in a 400-nt circle was detected in 23% of trials, while an 80-codon ORF in a 246-nt circle, where 82 codons is the maximum, was detected in 97% **(Figure 2** **and Supplemental Table 2)**. We assume that this behavior follows from the conservative design of the null. A sequence that encodes protein is depleted in stop codons; its composition-matched shuffles inherit that depletion and therefore generate long ORFs of their own, leaving the longest-ORF statistic a limited opportunity to discriminate unless the ORF is close to the entire length of the genome. The regime in which the test is well powered potentially suits the computational assessment of viroids. Because their genomes are generally <500 nt (51, 52), any protein of appreciable size would have to be encoded by an ORF occupying most of the molecule – exactly the configuration seen in the one documented case of a viroid-like circular RNA that does encode a protein, where a 16-kDa product is translated from a 220-nt circle (30).

**Figure 2.**
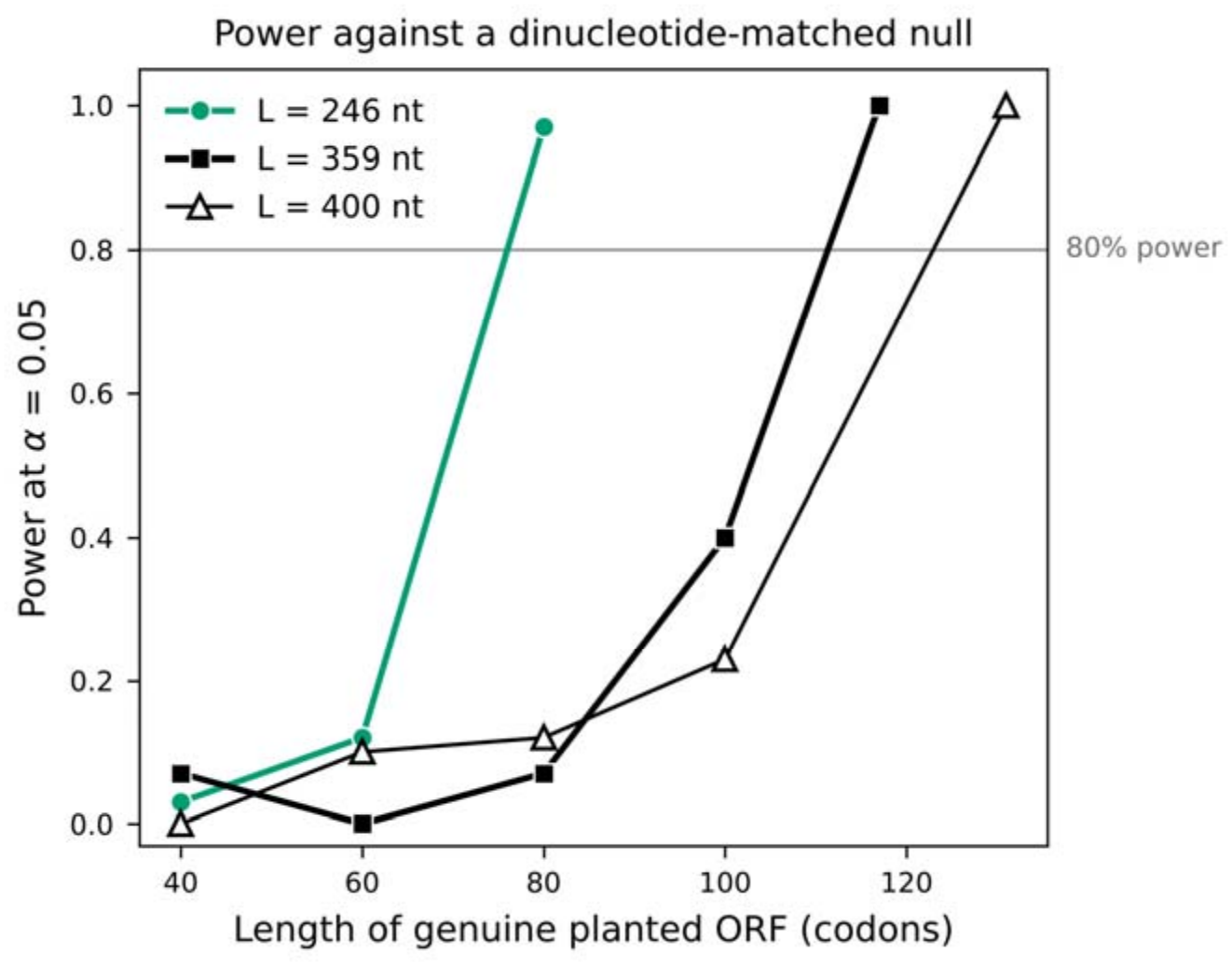
Dependence of detection power on the fraction of the genome occupied by ORF. Power to detect a genuine planted ORF against 199 dinucleotide-preserving shuffles of the same molecule, at three genome lengths; 40 constructs per point, α = 0.05.

### Viroid genomes match their own null

Applied to the 31 viroid genomes, the pipeline returned no candidate protein-coding regions. Under the one-pass rule, no ORF exceeded its own dinucleotide-matched null by more than chance; after Benjamini–Hochberg adjustment, no genome reached *q* < 0.05 under either statistic **(Table 3** **and Supplemental Table 3)**. The median longest ORF was 31 codons against a matched-null median of 42 **(Table 3)**. The largest found ORF was 116 codons (pepper chat fruit viroid), which is the arithmetic maximum for a 348-nt circle under the one-pass rule and lies within the upper tail of the range that chance produces in a circle of that composition **(Table 1)** and was not significant against that genome’s own shuffles. PSTVd, whose 359 nt would permit an ORF of up to 119 codons, contained no ORFs **(Table 3)**. The two-pass rule (span ≤ 2L + 3) led to the same result, and no viroid genome reached statistical significance. The smallest unadjusted *p* value was 0.059 (citrus bark cracking viroid), with 136 codons against a matched-null median of 63, and after adjustment across genomes no genome approached *q* < 0.05 **(Supplemental Table 4**). The median observed two-pass ORF was 24 codons against a matched-null median of 40, indicating that viroids, in fact, carry less ORF content than their own composition predicts, and 12 of the 31 contained no two-pass ORF at all **(Supplemental Table 4)**. Power under the two-pass rule was broadly similar to the one-pass rule across most conditions, but lower for planted ORFs approaching the single-circuit maximum **(Supplemental Table 2)**. Start codons were scarce and did not exceed the number predicted by the composition. Across the 31 genomes, ∼73 AUGs were observed on the two strands against ∼90 expected from matched shuffles, a ratio of 0.81, with 22 of the 31 genomes below their own expectation (combined Monte Carlo *p* = 0.014) **(Supplemental Table 5)**. Under independent bases at each genome’s GC content, 270 AUGs would be expected, so the observed count was a 3.7-fold absolute depletion, of which 91% was already accounted for by mononucleotide and dinucleotide composition.

**Table 3.** Viroid genomes analyzed, with measured length and GC content and longest ORF under the one-pass rule. Expected values are means over 10,000 dinucleotide-preserving shuffles of each genome. No genome reached *q* < 0.05.

| Genome | Length (nt) | GC (%) | Longest ORF | Null ORF |
|---|---|---|---|---|
| Apple hammerhead viroid | 434 | 52.3 | 31 | 47 |
| Chrysanthemum chlorotic mottle viroid | 399 | 56.1 | 97 | 52 |
| Citrus exocortis viroid | 371 | 59.8 | 42 | 75 |
| Columnea latent viroid | 370 | 58.1 | 38 | 42 |
| Iresine viroid I | 370 | 61.6 | 90 | 57 |
| Australian grapevine viroid | 369 | 58.0 | 4 | 35 |
| Grapevine yellow speckle viroid 1 | 367 | 60.5 | 0 | 41 |
| Grapevine yellow speckle viroid 2 | 363 | 60.3 | 95 | 64 |
| Coleus blumei viroid 3 | 361 | 55.7 | 23 | 51 |
| Tomato apical stunt viroid | 360 | 55.6 | 50 | 70 |
| Tomato chlorotic dwarf viroid | 360 | 56.7 | 0 | 35 |
| Tomato planta macho viroid | 360 | 57.5 | 0 | 54 |
| Potato spindle tuber viroid | 359 | 58.2 | 0 | 27 |
| Chrysanthemum stunt viroid | 354 | 52.8 | 24 | 27 |
| Pepper chat fruit viroid | 348 | 59.2 | 116 | 55 |
| Dahlia latent viroid | 342 | 58.8 | 0 | 0 |
| Peach latent mosaic viroid | 338 | 52.7 | 103 | 56 |
| Eggplant latent viroid | 335 | 54.0 | 81 | 54 |
| Citrus viroid VI | 331 | 59.2 | 48 | 45 |
| Apple scar skin viroid | 330 | 60.0 | 0 | 27 |
| Citrus bent leaf viroid | 318 | 59.4 | 0 | 0 |
| Pear blister canker viroid | 314 | 60.5 | 0 | 3 |
| Hop stunt viroid | 302 | 55.6 | 87 | 55 |
| Apple dimple fruit viroid | 300 | 62.3 | 61 | 38 |
| Citrus dwarfing viroid | 294 | 54.4 | 6 | 34 |
| Citrus viroid V | 294 | 60.9 | 0 | 47 |
| Citrus bark cracking viroid | 286 | 55.6 | 95 | 63 |
| Hop latent viroid | 256 | 57.0 | 71 | 40 |
| Coconut tinangaja viroid | 254 | 60.2 | 0 | 40 |
| Coleus blumei viroid 1 | 249 | 55.4 | 0 | 11 |
| Avocado sunblotch viroid | 247 | 38.1 | 63 | 33 |

### Detection of protein-coding potential of SS-Ob and scRYMV

We then asked whether the established computational pipeline could detect a coding signal in circRNAs that are known to encode proteins. Two positive controls were analyzed: the satellite RNA of rice yellow mottle virus (scRYMV; 220 nt), which encodes a 16-kDa protein (30), and SS-Ob (1,137 nt), a viroid-like circular RNA whose genome is predicted to encode a single protein of the Oblin-1 superfamily (28). We first analyzed scRYMV (which genome consists of RNA of viroid size (53)) and found that our pipeline was able to confidently (*p* = 0.016) recover the published coding sequence **(Figure 3)**. Furthermore, we detected a single AUG located on the (+) strand and lying within the UGAUGA motif at position 46 opening a frame whose first in-frame stop codon lies 438 nt downstream, giving 146 codons and a span of 441 nt (precisely two circuits of the molecule). It should be noted that under the one-pass rule the frame reached no stop codon within a single circuit, and no ORF was reported on the (+) strand at all, and the longest ORF in the molecule was 37 codons on the (−) strand against a matched-null medi*a*n of 44 (*p* = 0.62). Under the permissive rule the genuine ORF was still missed, because its 441-nt span exceeds the 440-nt cap only by one nucleotide, and the longest ORF remained 3*7* codons (*p* = 0.83). The one-pass rule therefore appears to be a better test for coding sequences contained within a single circuit.

**Figure 3.**
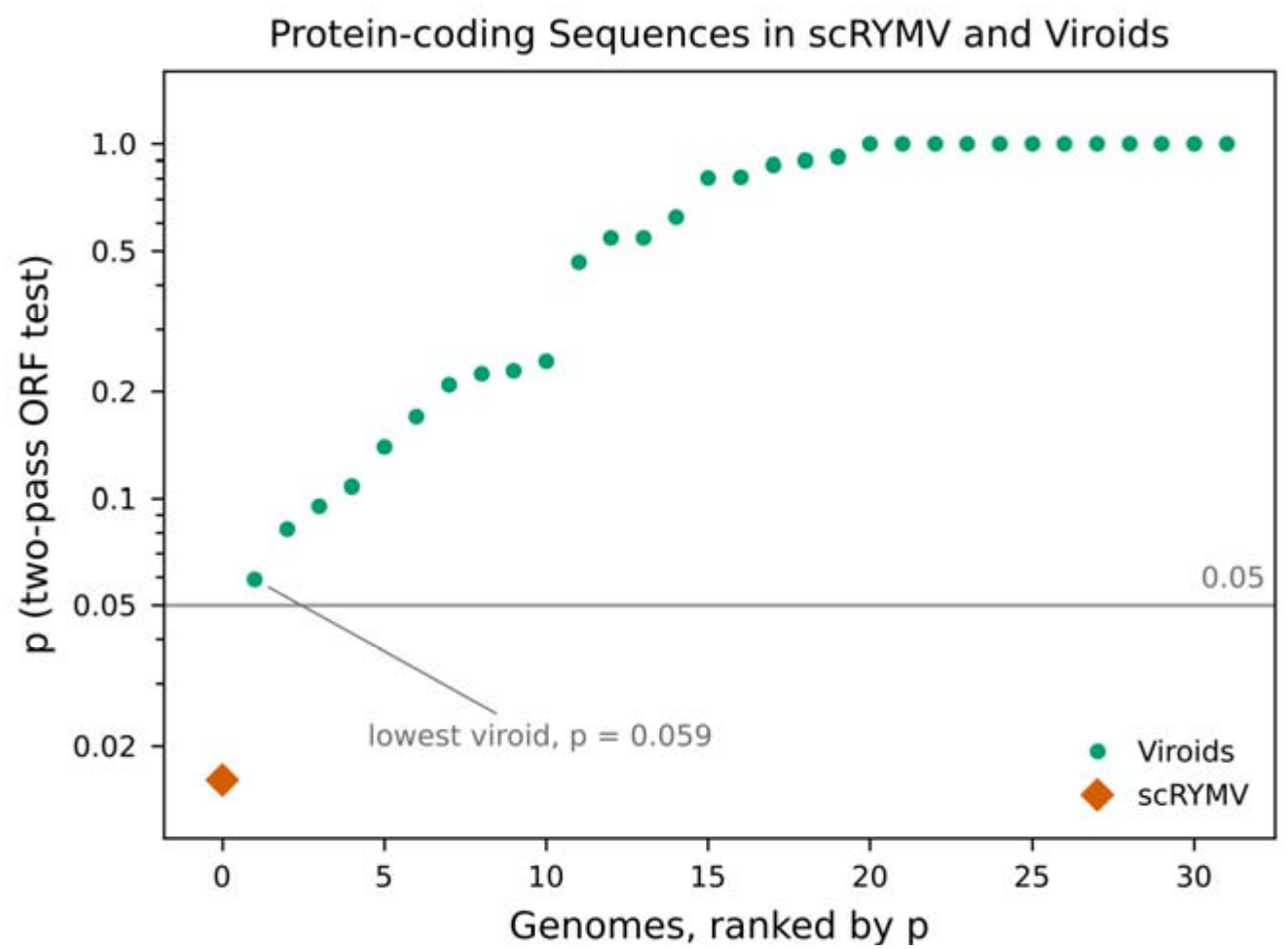
Protein-coding sequences in scRYMV and viroids under the two-pass ORF rule. Each viroid genome was compared with 2,000 dinucleotide-preserving shuffles of itself and scRYMV with 10,000; viroid genomes are ranked by *p*. scRYMV (220 nt), which encodes a known 16-kDa protein, reaches *p* = 0.016, whereas no viroid genome reaches *p* < 0.05. Grey line: *p* = 0.05.

The coding sequence of SS-Ob was also recovered, without any restriction of strand or reading frame. The longest ORF under the one-pass rule was 230 codons, occupying 61% of the genome, against a matched-null median of 61 codons, a 95th percentile of 106 and a maximum of 238 across 10,000 shuffles (*p* = 0.0002; **Figure 4**). The frame-agnostic statistics agreed: ORF content was 410 codons against a null median of 201 (*p* = 0.0009), and the smallest stop-codon count among the six reading frames was 6 against a null median of 15 (*p* = 0.0005). The recovered ORF began at an AUG at position 51 of the (+) strand and ran to its first in-frame stop codon without interruption, giving a 231-residue product of approximately 25 kDa, consistent with the Oblin-1 protein reported for this element (28).

**Figure 4.**
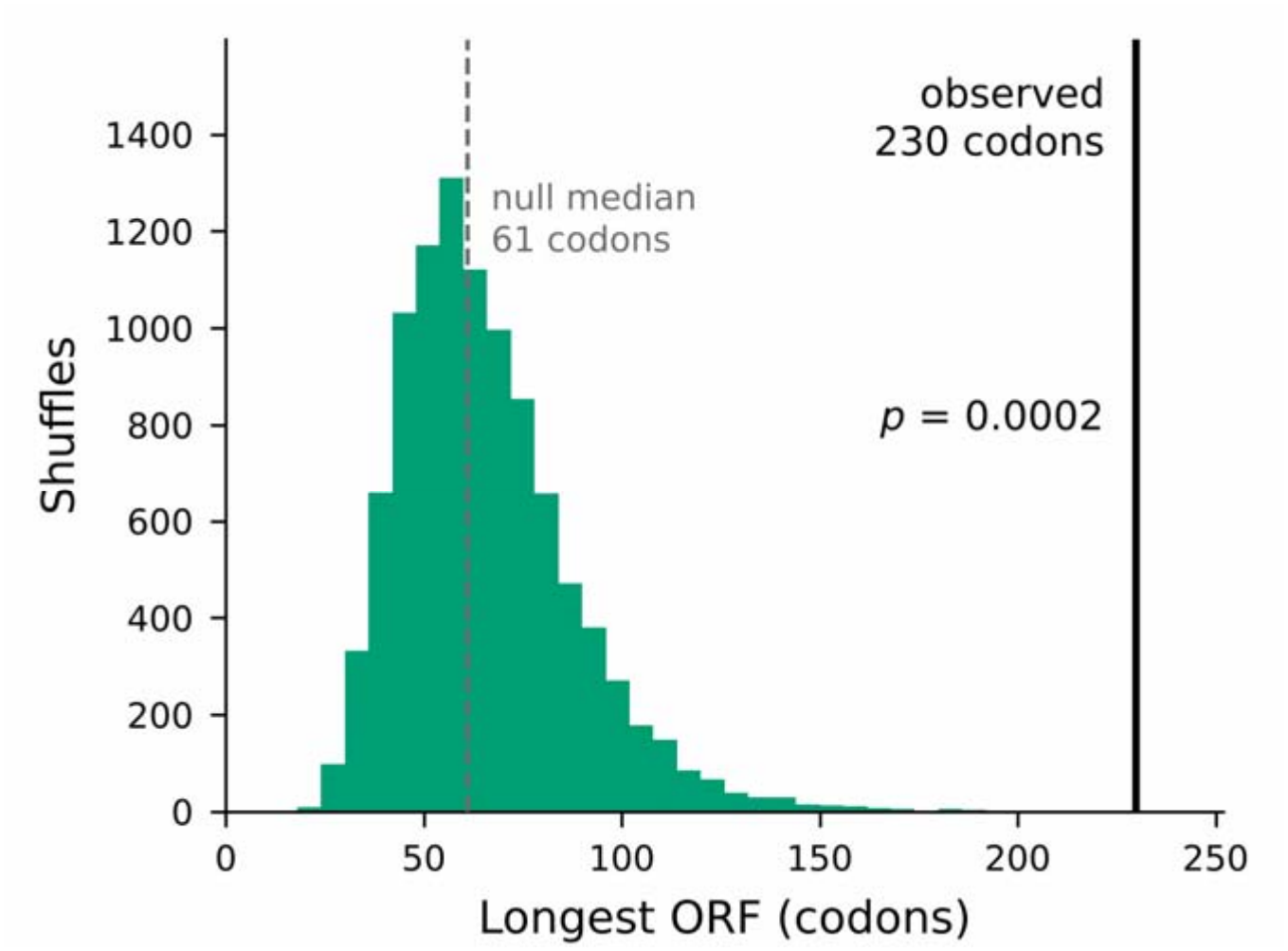
Recovery of the Oblin-1 open reading frame in SS-Ob. The longest AUG-initiated ORF in the 1,137-nt SS-Ob genome, scanned on both strands under the one-pass rule, is 230 codons and occupies 61% of the molecule. The histogram shows the same statistic for 10,000 dinucleotide-preserving shuffles of the genome (median 61 codons, 95th percentile 106, maximum 238); only one shuffle reached the observed value (*p* = 0.0002). Dashed line – null median; solid line – observed ORF.

## DISCUSSION

In this study, a broad screening of viroid genomes has been undertaken; it was demonstrated that currently known viroids, despite having computationally identifiable ORFs, are unlikely to have protein-coding potential. We found that roughly two thirds of GC-rich 359-nt random circles carry an ORF of at least 50 codons, and about one in seven carry one of at least 100 which is in line with studies indicating that random ORFs are, in fact, common by chance in viroid-sized circular RNAs (circRNAs) (54, 55). Applied to real viroid genomes, we observed that none of 31 genomes carried more ORF content than its own composition explains; start codons were correspondingly scarce, and 11 genomes remarkably contained no start codon on either strand.

It has been known for a long time that plant viruses can be protein-coding (56–59). Several lines of evidence indicated that viroids also may have protein-coding capacity. Infection of *Gynura aurantiaca* with exocortis viroid was accompanied by changes in expression of low molecular weight proteins (18), although this effect could result from the progression of the disease. Also, it was shown that circRNAs can be translated without a cap, via IRES-like elements or m6A (31–33). Further, viroid-like agents serve as an example that circular RNA genomes can encode proteins (27, 28). A virusoid of viroid size is translated directly by plant ribosomes (30). Besides, ambiviruses, viroid-like circular RNAs replicating in fungi, encode proteins from both polarities (60). A special emphasis in our study was therefore placed on ensuring that computational pipeline is sensitive in detecting ORFs. Analysis of scRYMV demonstrated that its genuine 146-codon ORF was significant against that genome’s own dinucleotide-matched shuffles; of note, detection was achievable at 220 nt only under a span rule admitting more than one circuit, since the real ORF exceeds the permissive cap by a single nucleotide.

Our data indicate that biology and pathogenic properties of viroids are likely attributed to RNA only. Viroid genomes are densely packed with cis-acting elements: promoters and origins for rolling-circle replication, the cleavage and ligation signals that resolve oligomeric intermediates, structural determinants governing systemic trafficking, and the duplex regions that serve as substrates for host RNA-silencing machinery (23, 24, 61). These elements are not arranged sequentially but are superimposed, and much of the genome is therefore constrained by the base-pairing requirements of the rod-like secondary structure on which those functions depend. A protein-coding frame would impose an additional layer of constraint – codon identity and reading-frame integrity – upon nucleotides that are already doubly constrained, and the three requirements would seldom be mutually satisfiable. The difficulty is compounded by the mutation rates measured in these replicons, among the highest recorded for any biological entity (62): at such rates the length of sequence that selection can maintain is sharply limited, and an additional coding constraint would be eroded faster than it could be fixed. Consistent with this interpretation, the mechanisms for which direct evidence exists are almost entirely RNA-mediated. Viroid-derived small RNAs direct the cleavage or translational repression of host transcripts whose silencing recapitulates elements of disease (63), and direct interactions between viroid RNA and host proteins account for further aspects of replication, trafficking and symptom development (10, 21). Reports of viroid RNA in ribosomal fractions (64) therefore should likely be interpreted as evidence of interference with ribosome biogenesis rather than evidence of translation. Our analyses are in line with these observations. The depletion of start codons in viroid genomes was modest, was largely accounted for by mononucleotide and dinucleotide composition, and did not survive a specificity control applied across all 64 trinucleotides. Viroid genomes therefore displayed neither the positive signatures expected of coding sequence nor the active avoidance of start codons that sustained selection against translation would be expected to cause. They appear instead as sequences upon which translational selection has not acted in either direction, as would be expected of molecules whose function might be based entirely on RNA-dependent activities.

There are several limitations in this study. The null models assume independent bases or a first-order chain and ignore secondary structure and codon bias. Furthermore, only AUG starts were scanned, whereas near-cognate and non-canonical initiation sites (65, 66) were not included in the analysis. Also, the coding capacity of SS-Ob remains to be rather inferred than observed (although indirect evidence is relatively strong and is based on the conservation of Oblin-1 ORF across tens of thousands of obelisks (28, 29, 67)). Strictly speaking, therefore, SS-Ob establishes that our pipeline can recover a confidently predicted coding sequence, while scRYMV, whose 16-kDa product has been detected experimentally (30), provides the control for a protein that is known to be translated. Also, our algorithm, although reliably detecting proteins, may not be able to detect very short peptides, so further computational and wet lab high-throughput screening assays are needed to fully assess the translational capacity of viroids.

## Data and code availability

The simulation, null models, dinucleotide-preserving shuffle, power analysis, real-genome analysis are available as a standalone Python package upon request.

## Author’s Contributions

IOB conceived the study, designed and implemented the computational analyses, analyzed and interpreted results, and wrote the manuscript.

