## Supplemental Tables 1-5 for "Null-model Expectations for Protein-coding Potential in Viroid Genomes"

Ilya O. Blokhin

**Supplemental Table 1.** Representative viroids and parameters used to define the simulation. PSTVd, potato spindle tuber viroid; CEVd, citrus exocortis viroid; HSVd, hop stunt viroid; CTiVd, coconut tinangaja viroid; ASBVd, avocado sunblotch viroid; PLMVd, peach latent mosaic viroid; CChMVd, chrysanthemum chlorotic mottle viroid; ELVd, eggplant latent viroid. Lengths and GC contents are ranges across reported sequence variants of each species, reflecting the quasi-species structure of some viroid populations. Characteristics of the specific viroid genomes analyzed in this study are provided in Table 3.

| Viroid | Family / genus | Length (nt) | Replication | Hammerhead ribozyme | Approx. GC (%) |
| --- | --- | --- | --- | --- | --- |
| PSTVd | *Pospiviroidae* / *Pospiviroid* | 356–361 | Nucleus | No | ~57–60 |
| CEVd | *Pospiviroidae* / *Pospiviroid* | 370–375 | Nucleus | No | ~55–60 |
| HSVd | *Pospiviroidae* / *Hostuviroid* | 294–303 | Nucleus | No | ~55 |
| CTiVd | *Pospiviroidae* / *Cocadviroid* | 254 | Nucleus | No | ~60 |
| ASBVd | *Avsunviroidae* / *Avsunviroid* | 246–251 | Chloroplast | Yes | ~38 |
| PLMVd | *Avsunviroidae* / *Pelamoviroid* | 336–351 | Chloroplast | Yes | ~52–54 |
| CChMVd | *Avsunviroidae* / *Pelamoviroid* | 398–401 | Chloroplast | Yes | ~54–56 |
| ELVd | *Avsunviroidae* / *Elaviroid* | 333–335 | Chloroplast | Yes | ~54 |

**Supplemental Table 2.** Power to detect a planted ORF under the one-pass and two-pass rules (40 constructs per condition, 199 dinucleotide-preserving shuffles each, α = 0.05, 54% GC).

| **L (nt)** | **Planted ORF (codons)** | **Rule** | **Median observed longest ORF** | **Median *p*** | **Power at α = 0.05** |
| --- | --- | --- | --- | --- | --- |
| 246 | 40 | one-pass | 40 | 0.490 | 0.03 |
| 246 | 60 | one-pass | 64 | 0.193 | 0.12 |
| 246 | 60 | two-pass | 60 | 0.232 | 0.05 |
| 246 | 80 | one-pass | 80 | 0.020 | 0.97 |
| 246 | 80 | two-pass | 80 | 0.020 | 0.90 |
| 359 | 40 | one-pass | 54 | 0.500 | 0.07 |
| 359 | 60 | one-pass | 60 | 0.278 | 0.00 |
| 359 | 80 | one-pass | 80 | 0.158 | 0.07 |
| 359 | 80 | two-pass | 80 | 0.175 | 0.15 |
| 359 | 100 | one-pass | 100 | 0.055 | 0.40 |
| 359 | 100 | two-pass | 100 | 0.075 | 0.20 |
| 359 | 117 | one-pass | 117 | 0.010 | 1.00 |
| 359 | 117 | two-pass | 117 | 0.033 | 0.65 |
| 400 | 40 | one-pass | 58 | 0.500 | 0.00 |
| 400 | 60 | one-pass | 64 | 0.427 | 0.10 |
| 400 | 80 | one-pass | 80 | 0.198 | 0.12 |
| 400 | 100 | one-pass | 100 | 0.075 | 0.23 |
| 400 | 100 | two-pass | 100 | 0.065 | 0.35 |
| 400 | 120 | one-pass | 120 | 0.025 | 0.93 |
| 400 | 120 | two-pass | 120 | 0.035 | 0.70 |
| 400 | 131 | one-pass | 131 | 0.005 | 1.00 |

**Supplemental Table 3.** The 31 viroid genomes under the two frame-agnostic statistics that detected the protein-coding region of SS-Ob. Each genome is compared with 4,000 dinucleotide-preserving shuffles of itself. ORF content is the sum of the longest ORF in each of the six reading frames; min stops is the smallest stop-codon count among those frames, for which a small value indicates coding. After Benjamini–Hochberg adjustment across the 31 genomes no genome reached *q* < 0.05 under either statistic (smallest *q* = 0.79 and 1.00 respectively).

| **Genome** | **Length (nt)** | **ORF content** | **Null median** | ***p*** | **Min stops** | **Null median** | ***p*** |
| --- | --- | --- | --- | --- | --- | --- | --- |
| Grapevine yellow speckle viroid 2 | 363 | 191 | 75 | 0.056 | 1 | 1 | 0.938 |
| Iresine viroid I | 370 | 178 | 77 | 0.069 | 1 | 1 | 0.682 |
| Chrysanthemum chlorotic mottle viroid | 399 | 173 | 89 | 0.099 | 1 | 2 | 0.286 |
| Eggplant latent viroid | 335 | 169 | 98 | 0.116 | 1 | 2 | 0.423 |
| Hop stunt viroid | 302 | 145 | 81 | 0.142 | 0 | 1 | 0.212 |
| Avocado sunblotch viroid | 247 | 100 | 59 | 0.154 | 2 | 2 | 0.692 |
| Apple dimple fruit viroid | 300 | 87 | 47 | 0.229 | 1 | 1 | 0.744 |
| Hop latent viroid | 256 | 72 | 53 | 0.339 | 0 | 1 | 0.205 |
| Peach latent mosaic viroid | 338 | 147 | 130 | 0.379 | 2 | 2 | 0.652 |
| Columnea latent viroid | 370 | 73 | 54 | 0.379 | 2 | 1 | 0.941 |
| Citrus viroid VI | 331 | 70 | 60 | 0.433 | 3 | 1 | 1.000 |
| Chrysanthemum stunt viroid | 354 | 24 | 34 | 0.613 | 3 | 2 | 0.942 |
| Tomato apical stunt viroid | 360 | 57 | 100 | 0.756 | 1 | 1 | 0.799 |
| Coleus blumei viroid 3 | 361 | 42 | 87 | 0.815 | 0 | 2 | 0.087 |
| Apple hammerhead viroid | 434 | 61 | 109 | 0.870 | 4 | 4 | 0.661 |
| Citrus exocortis viroid | 371 | 42 | 108 | 0.875 | 1 | 1 | 0.816 |
| Australian grapevine viroid | 369 | 4 | 48 | 0.908 | 2 | 2 | 0.717 |
| Citrus dwarfing viroid | 294 | 6 | 49 | 0.936 | 2 | 2 | 0.892 |
| Citrus bark cracking viroid | 286 | 24 | 106 | 0.968 | 0 | 1 | 0.270 |
| Apple scar skin viroid | 330 | 0 | 29 | 1.000 | 1 | 1 | 0.559 |
| Citrus bent leaf viroid | 318 | 0 | 0 | 1.000 | 1 | 1 | 0.703 |
| Citrus viroid V | 294 | 0 | 60 | 1.000 | 0 | 1 | 0.311 |
| Coconut tinangaja viroid | 254 | 0 | 52 | 1.000 | 0 | 1 | 0.230 |
| Coleus blumei viroid 1 | 249 | 0 | 10 | 1.000 | 2 | 1 | 0.997 |
| Dahlia latent viroid | 342 | 0 | 0 | 1.000 | 0 | 2 | 0.085 |
| Grapevine yellow speckle viroid 1 | 367 | 0 | 49 | 1.000 | 1 | 1 | 0.653 |
| Pear blister canker viroid | 314 | 0 | 1 | 1.000 | 0 | 1 | 0.366 |
| Pepper chat fruit viroid | 348 | 0 | 68 | 1.000 | 0 | 1 | 0.241 |
| Potato spindle tuber viroid | 359 | 0 | 27 | 1.000 | 1 | 1 | 0.728 |
| Tomato chlorotic dwarf viroid | 360 | 0 | 41 | 1.000 | 1 | 1 | 0.599 |
| Tomato planta macho viroid | 360 | 0 | 58 | 1.000 | 0 | 1 | 0.368 |

**Supplemental Table 4.** Viroid genomes under the two-pass rule (span ≤ 2L + 3). Each genome is compared with 2,000 dinucleotide-preserving shuffles of itself; *q* values are Benjamini–Hochberg adjusted across genomes.

| **Genome** | **Length (nt)** | **Two-pass ORF (codons)** | **Matched-null median** | **Matched-null 95th pct** | ***p*** | ***q*** |
| --- | --- | --- | --- | --- | --- | --- |
| Citrus bark cracking viroid | 286 | 136 | 63 | 140 | 0.059 | 0.75 |
| Peach latent mosaic viroid | 338 | 103 | 56 | 113 | 0.082 | 0.75 |
| Chrysanthemum chlorotic mottle viroid | 399 | 97 | 50 | 110 | 0.095 | 0.75 |
| Avocado sunblotch viroid | 247 | 63 | 33 | 75 | 0.108 | 0.75 |
| Grapevine yellow speckle viroid 2 | 363 | 95 | 53 | 110 | 0.139 | 0.75 |
| Hop latent viroid | 256 | 71 | 39 | 103 | 0.170 | 0.75 |
| Hop stunt viroid | 302 | 87 | 55 | 124 | 0.209 | 0.75 |
| Eggplant latent viroid | 335 | 81 | 53 | 112 | 0.224 | 0.75 |
| Apple dimple fruit viroid | 300 | 61 | 35 | 84 | 0.229 | 0.75 |
| Iresine viroid I | 370 | 90 | 57 | 143 | 0.243 | 0.75 |
| citrus viroid VI | 331 | 48 | 45 | 129 | 0.464 | 1.00 |
| Columnea latent viroid | 370 | 38 | 42 | 129 | 0.544 | 1.00 |
| Chrysanthemum stunt viroid | 354 | 24 | 26 | 79 | 0.545 | 1.00 |
| Tomato apical stunt viroid | 360 | 50 | 61 | 112 | 0.624 | 1.00 |
| Citrus exocortis viroid | 371 | 42 | 75 | 157 | 0.806 | 1.00 |
| Apple hammerhead viroid | 434 | 31 | 47 | 97 | 0.808 | 1.00 |
| Coleus blumei viroid 3 | 361 | 23 | 51 | 122 | 0.874 | 1.00 |
| Australian grapevine viroid | 369 | 4 | 33 | 96 | 0.901 | 1.00 |
| Citrus dwarfing viroid | 294 | 6 | 33 | 80 | 0.920 | 1.00 |
| Potato spindle tuber viroid | 359 | 0 | 25 | 120 | 1.000 | 1.00 |
| Tomato chlorotic dwarf viroid | 360 | 0 | 33 | 92 | 1.000 | 1.00 |
| Tomato planta macho viroid | 360 | 0 | 45 | 108 | 1.000 | 1.00 |
| Pepper chat fruit viroid | 348 | 0 | 47 | 105 | 1.000 | 1.00 |
| Dahlia latent viroid | 342 | 0 | 0 | 54 | 1.000 | 1.00 |
| Coconut tinangaja viroid | 254 | 0 | 40 | 95 | 1.000 | 1.00 |
| Apple scar skin viroid | 330 | 0 | 25 | 83 | 1.000 | 1.00 |
| Pear blister canker viroid | 314 | 0 | 2 | 90 | 1.000 | 1.00 |
| Citrus bent leaf viroid | 318 | 0 | 0 | 57 | 1.000 | 1.00 |
| Citrus viroid V | 294 | 0 | 40 | 87 | 1.000 | 1.00 |
| Grapevine yellow speckle viroid 1 | 367 | 0 | 40 | 125 | 1.000 | 1.00 |
| Coleus blumei viroid 1 | 249 | 0 | 9 | 63 | 1.000 | 1.00 |

**Supplemental Table 5.** Observed and composition-matched expected AUG counts for the 31 viroid genomes, on the two circular strands. Expected values are means over 10,000 dinucleotide-preserving shuffles of each genome.

| **Genome** | **Length (nt)** | **GC (%)** | **AUG obs.** | **AUG exp.** |
| --- | --- | --- | --- | --- |
| Apple hammerhead viroid | 434 | 52.3 | 9 | 7.6 |
| Chrysanthemum chlorotic mottle viroid | 399 | 56.1 | 4 | 4.1 |
| Citrus exocortis viroid | 371 | 59.8 | 1 | 3.8 |
| Columnea latent viroid | 370 | 58.1 | 3 | 2.1 |
| Iresine viroid I | 370 | 61.6 | 4 | 2.9 |
| Australian grapevine viroid | 369 | 58.0 | 1 | 2.3 |
| Grapevine yellow speckle viroid 1 | 367 | 60.5 | 0 | 1.9 |
| Grapevine yellow speckle viroid 2 | 363 | 60.3 | 4 | 2.7 |
| Coleus blumei viroid 3 | 361 | 55.7 | 3 | 3.8 |
| Tomato apical stunt viroid | 360 | 55.6 | 3 | 3.6 |
| Tomato chlorotic dwarf viroid | 360 | 56.7 | 0 | 1.8 |
| Tomato planta macho viroid | 360 | 57.5 | 0 | 2.0 |
| Potato spindle tuber viroid | 359 | 58.2 | 0 | 1.2 |
| Chrysanthemum stunt viroid | 354 | 52.8 | 1 | 1.9 |
| Pepper chat fruit viroid | 348 | 59.2 | 1 | 2.6 |
| Dahlia latent viroid | 342 | 58.8 | 0 | 0.4 |
| Peach latent mosaic viroid | 338 | 52.7 | 9 | 8.1 |
| Eggplant latent viroid | 335 | 54.0 | 8 | 4.8 |
| Citrus viroid VI | 331 | 59.2 | 4 | 2.6 |
| Apple scar skin viroid | 330 | 60.0 | 0 | 1.5 |
| Citrus bent leaf viroid | 318 | 59.4 | 0 | 0.4 |
| Pear blister canker viroid | 314 | 60.5 | 0 | 0.7 |
| Hop stunt viroid | 302 | 55.6 | 5 | 3.6 |
| Apple dimple fruit viroid | 300 | 62.3 | 3 | 2.2 |
| Citrus dwarfing viroid | 294 | 54.4 | 1 | 2.8 |
| Citrus viroid V | 294 | 60.9 | 0 | 2.7 |
| Citrus bark cracking viroid | 286 | 55.6 | 3 | 5.1 |
| Hop latent viroid | 256 | 57.0 | 2 | 2.8 |
| Coconut tinangaja viroid | 254 | 60.2 | 0 | 2.8 |
| Coleus blumei viroid 1 | 249 | 55.4 | 0 | 0.9 |
| Avocado sunblotch viroid | 247 | 38.1 | 4 | 4.3 |
| **All 31 genomes** |  |  | **73** | **90.1** |
